# Cryo-EM reveals a tilted-axis DNA rotation mechanism and dynamic DNA constraint by human nuclear topoisomerase I and comparison with yeast and human mitochondrial homologs

**DOI:** 10.64898/2026.12.18.775195

**Authors:** Xi Yang, Yeonee Seol, Hongliang Zhang, Keir C. Neuman, Yves Pommier

## Abstract

Eukaryotic DNA topoisomerase I (TOP1) relaxes DNA supercoiling through controlled rotation of cleaved DNA, but the structural basis of this process has been unclear. Here, cryo-EM structures, biochemical assays and single-molecule measurements reveal how TOP1 constrains DNA during relaxation. Human TOP1 induces a pronounced DNA kink and dynamically confines the downstream duplex through the linker, nose cone and a flexible N-terminal segment. These features support a tilted-axis rotation mechanism permitting DNA swiveling while preserving tight upstream DNA clamping. Yeast TOP1 contains a unique L-shaped linker encircling DNA and shows strain-dependent bimodal DNA relaxation kinetics. Human mitochondrial TOP1 (TOP1mt) shows weaker electrostatic interactions with downstream DNA, consistent with its greater torque sensitivity than nuclear TOP1. These findings establish a structural framework for controlled DNA rotation and show how evolutionary variations in DNA-binding elements tune TOP1 relaxation across enzymes.

## Introduction

DNA topoisomerase I (TOP1) is a type IB topoisomerase that relaxes DNA supercoiling generated during transcription, replication and other DNA transactions^1,2^. TOP1 transiently cleaves one strand of duplex DNA through nucleophilic attack by its catalytic tyrosine, forming a covalent 3′-phosphotyrosyl intermediate and leaving a free 5′-hydroxyl DNA-end. The torsional energy stored in supercoiled DNA then drives rotation of the cleaved DNA strand around the intact strand, followed by realignment of the DNA ends and religation^3,4^.

Early crystal structures of human TOP1-DNA complexes established the structural framework for the enzyme reaction^3,5,6^. TOP1 forms a protein clamp that encircles duplex DNA, aligning the active-site tyrosine and scissile phosphate for cleavage and religation. These structures account for the “controlled rotation” model^3^, in which TOP1 tightly anchors the DNA on one side of the cleavage site while allowing the downstream duplex to rotate around the intact strand. Rather than acting as a simple nicking enzyme that permits unrestricted DNA rotation, TOP1 is proposed to control this rotation through interactions with the enzyme core, linker and nose-cone regions^3,7^ (Fig. 1a,b).

**Fig. 1.**
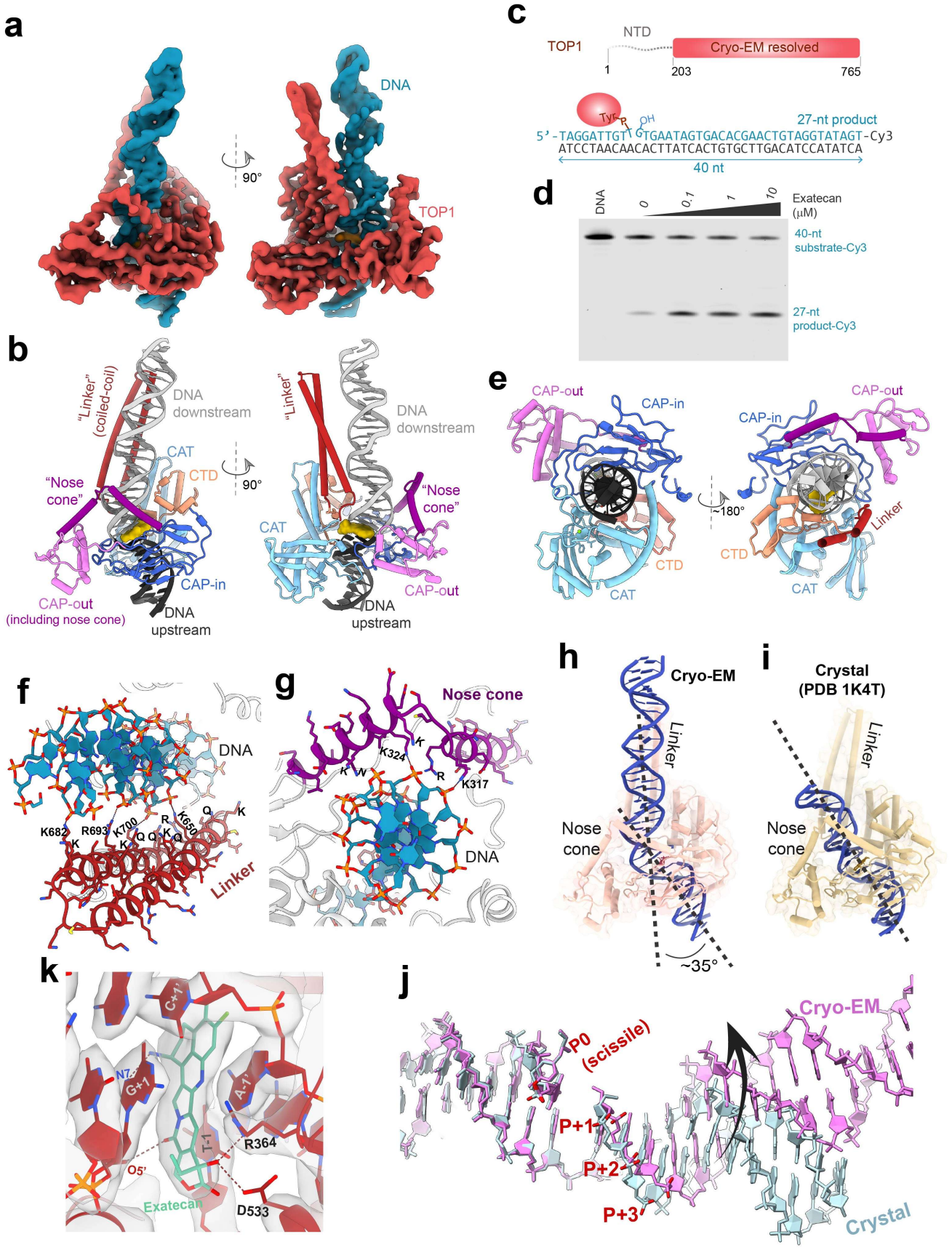
Cryo-EM structure of human TOP1 reveals pronounced DNA kinking and partitioned DNA constraint. **a**, Cryo-EM reconstruction of the human TOP1-DNA cleavage complex (TOP1cc) trapped by exatecan. **b,** Atomic model of the TOP1cc, with the catalytic domain (CAT), C-terminal domain (CTD), inner and outer CAP regions (CAP-in and CAP-out) and linker indicated. The upstream and downstream DNA duplex is shown in light and dark grey, respectively. **c,** Scheme of the human TOP1 construct and 40-bp DNA substrate used for cryo-EM analysis. The cleavage site and covalent 3′-phosphotyrosyl linkage are indicated. The red bar indicates the TOP1 region resolved by cryo-EM, whereas the dashed line indicates the unresolved N-terminal region. **d,** TOP1 cleavage assay using the 40-bp DNA substrate in the absence and presence of indicated concentrations of exatecan. The Cy3-labeled DNA substrate and cleavage product (highlighted in blue in **a**) resolved by urea-PAGE are indicated. **e,** Different views of the structure in **d**, highlighting the upstream DNA-binding clamp formed by the CAT, CTD, and CAP-in regions. **f, g,** Interactions of the downstream DNA with the linker (**f**) and nose cone (**g**). Numbered residues directly contacting the DNA phosphate backbone. Interactions are shown as dashed lines. Additional unnumbered residues positioned to potentially contact DNA during rotation are also labelled. **h, i,** Comparison of the cryo-EM and crystal structures of TOP1cc. The cryo-EM structure exhibits an approximately 35° kink between the upstream and downstream DNA, which is not observed in the crystal structure. **j,** Superimposition of the cryo-EM and crystal structures showing that divergence of the downstream DNA trajectories begins at the +2 phosphate (P+2). P0 denotes the scissile phosphate, and P0′ the phosphate on the non-scissile strand opposite P0. **k,** Cryo-EM map (contour level 0.247) and model of the exatecan binding pocket in the human TOP1cc. DNA bases involved in drug stacking and TOP1 residues and DNA atoms forming hydrogen bonds with exatecan are highlighted.

Single-molecule measurements provided mechanistic support for the controlled rotation model. TOP1 relaxes only a limited number of supercoils during each cleavage-religation cycle, and the number of turns removed does not directly depend on DNA torque, indicating that DNA rotation encounters resistance rather than proceeding freely^4,8^. Consistent with this model, human nuclear TOP1 and TOP1mt, which contain the linker and nose cone, exerts substantially greater control over DNA rotation than viral Topo IB enzymes lacking these accessory motifs^4,8^. Biochemical and computational studies further implicate the linker as an important regulator of TOP1 catalysis. Altering the linker flexibility changes DNA relaxation and religation kinetics as well as sensitivity to TOP1-targeting drugs^9,10^.

Despite these advances, the structural basis of controlled rotation remains incompletely understood. Although the positively charged linker has long been proposed to restrain the rotating DNA^3^, existing human TOP1-DNA crystal structures provide limited information about the geometry and extent of linker-DNA interactions. How TOP1 maintains sufficient contact with the rotating duplex to regulate its motion and the efficiency of DNA religation that requires the precise alignment of two broken DNA ends while simultaneously permitting rapid DNA rotation is therefore unclear. Moreover, TOP1 linker architectures vary substantially among species, yet how these structural differences influence DNA rotation and relaxation kinetics has received little attention.

Here, we combine cryo-electron microscopy (cryo-EM), comparative structural analysis, biochemical assays and single-molecule measurements to define the structural principles underlying TOP1-mediated DNA relaxation. Cryo-EM structure of the human TOP1 (nuclear) cleavage complex reveals previously unobserved features: a ∼35° DNA kink at the cleavage site and an interaction network that constrains the downstream DNA segment. These features suggest a tilted-axis rotation mechanism in which the downstream duplex swivels along an axis tilted relative to the upstream DNA segment while remaining dynamically constrained by the linker, nose cone and a portion of the N-terminal domain (NTD). This geometry may enable TOP1 to maintain control over DNA rotation. Additionally, the imposed DNA kink could explain the preferential binding of TOP1 to supercoiled DNA as the inherent bending of supercoiled DNA could energetically favor the TOP1 binding-induced bending. Comparative analyses further reveal distinct linker architectures in human and yeast TOP1 that correlate with differences in DNA rotation kinetics. Finally, comparing human nuclear TOP1 with mitochondrial TOP1 (TOP1mt) identifies differences in the electrostatic properties of their linker-DNA interfaces that provide a structural explanation for their previously observed differences in DNA rotational control. Together, these findings provide a structural framework for understanding how TOP1 dynamically constrains DNA during supercoil relaxation and how this mechanism is diversified across TOP1 enzymes.

## Results

### Human TOP1 introduces a unique kink on the DNA substrate

To prepare the human TOP1 cleavage complex (TOP1cc) for cryo-EM (Table 1), we incubated full-length hTOP1 with a 40-nt dsDNA substrate containing a dominant cleavage site (Fig. 1c,d). The TOP1cc structure could be resolved only in the presence of a TOP1 poison, exatecan, which stabilizes the DNA-cleaved intermediate^11^. The resulting cryo-EM map contains the conserved TOP1 core domains but lacks most of the flexible N-terminal domain (NTD) (Fig. 1a,b).

The DNA upstream of the cleavage site is tightly encircled by a rigid clamp formed by the catalytic domain (CAT; 434-635aa), the C-terminal domain (CTD; 713-765aa) and the inner layer of the CAP domain (CAP-in; 203-227aa & 340-433aa) (Fig. 1e), similar to the previously reported TOP1 crystal structures^5,6,12^. This clamp constrains the DNA backbone through specific interactions and forms a conserved catalytic pocket that precisely positions the nucleophilic tyrosine and scissile phosphate for cleavage and rejoining^5^. We also identified a previously undetected Mg²⁺ ion in the cryo-EM structure that likely stabilizes two peptide loops within the CAT domain (Fig. S1).

Downstream of the cleavage site, the DNA duplex aligns with the highly positively charged “linker”, a coiled-coil element extending from the catalytic core (Fig. 1b). Multiple lysine and arginine sidechains from the linker interact with the DNA phosphate backbone (Fig. 1f), orienting the downstream DNA at an angle of ∼35° relative to the upstream DNA and generating a local kink (Fig. 1h). This bent conformation is further stabilized by positively charged residues in the nose-cone motif, a triangular extension of the TOP1 core and part of the outer CAP region (CAP-out) (Fig. 1g), as well as the CTD. In contrast, the crystal structures of TOP1-DNA^5,6,13^ show a compact, straight DNA duplex (Fig. 1i), likely imposed by crystal packing through head-to-tail stacking of adjacent DNA molecules^5^. Superposition of the upstream DNA and conserved TOP1 core domains from the cryo-EM and crystal structures shows that the kink starts at the +2 phosphate downstream of the cleavage site (Fig. 1j).

Regarding drug binding, exatecan adopts a similar pose as camptothecin and derivatives^6,12^, but forms a substantially more extensive hydrogen-bonding network (Fig. 1k).

### Insights into the downstream DNA rotation along a tilted axis

When TOP1 cleaves a supercoiled DNA, tight clamping of the upstream DNA, together with its covalent linkage to TOP1, prevents rotation of the upstream segment relative to the enzyme. In contrast, the downstream DNA is expected to swivel around the intact strand while remaining constrained by dynamic, nonspecific electrostatic interactions with the flexible linker and nose cone.

During DNA relaxation, the kink at the cleavage site may have mechanistic consequences. First, DNA rotation along a tilted axis may reduce steric clashes between the rotating downstream DNA and TOP1’s catalytic core, thereby minimizing perturbations to DNA clamping (Fig. 2a). In this geometry, rotational movements can be accommodated primarily by the flexible linker and CAP-out motifs, which dynamically track the rotating DNA. In contrast, rotation around a non-tilted axis, as proposed in previous molecular simulations^7^, could require greater disruption of DNA clamping, increasing the risk of irreversible TOP1 cleavage and DNA damage. If tilted rotation disrupts base pairing at the +1 and +2 positions, a possibility not observed in our structures with relaxed DNA substrates, the rotational center could shift toward downstream phosphates, further reducing perturbations to DNA clamping during relaxation. Second, in general, DNA bending could increase the torsional drag on a rotating DNA^14^ and the TOP1 mediated DNA kink could slow down DNA rotation during relaxation. Third, the ∼35° DNA bend may bring the cleaved DNA ends into closer proximity (Fig. 2a,b), facilitating their realignment for religation. We find that this end-aligned configuration is further stabilized by interactions with the linker and nose cone (Fig. 1f,g). Moreover, DNA rotation in this bent conformation could increase steric clashes between the downstream DNA and these two protein motifs, thereby favouring the end-aligned state over rotated conformations. These effects promote DNA religation and minimize the risk of TOP1-mediated DNA damage in cells.

**Fig. 2.**
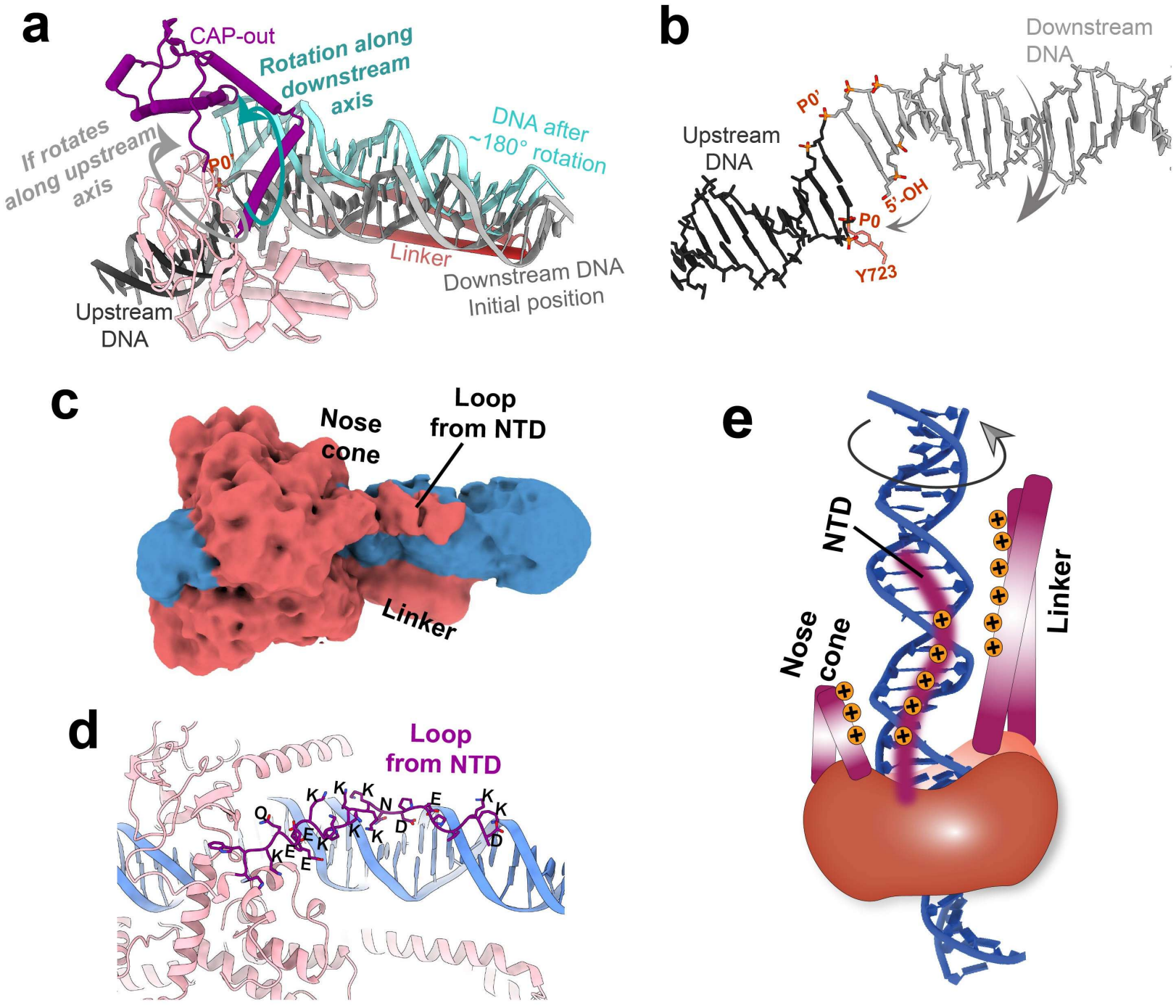
Tilted-axis DNA rotation and DNA-end protection by human TOP1. **a**, Model of the downstream DNA rotation around P0′ (the phosphate opposite the scissile phosphate) along the tilted axis. The initial position of the downstream DNA segment is shown in grey, and its predicted position after 180° rotation is shown in light blue. Arrows indicate DNA rotation along the tilted axis (blue) or the unfavored and untilted axis (grey). **b**, Geometry of the DNA in the human TOP1cc. Arrows illustrate DNA kinking and the potential consequence of bringing the cleaved DNA ends closer. Highlighted are the scissile phosphate (P0), the opposing phosphate (P0′), the covalently linked Tyr723 and the 5′-OH group of the cleaved DNA end. **c,** Gaussian-smoothed cryo-EM density revealing an extended segment of the N-terminal domain (NTD) contacting the downstream DNA. **d,** Rough model of the extended NTD loop based on the density in **c**. Electron-rich residues potentially involved in DNA interactions are highlighted. **e,** Model of the partitioned DNA-binding mechanism of TOP1. The upstream DNA is immobilized by the rigid catalytic clamp while the downstream DNA is dynamically confined by the linker, CAP-out domain (including the nose cone) and NTD through transient electrostatic interactions permitting controlled swivelling.

### Dynamic constraint of the downstream DNA segment by the TOP1 linker, nose cone and NTD

As described above, cryo-EM structures suggest that the rotation of the downstream DNA during supercoil relaxation is controlled by nonspecific electrostatic interactions with TOP1’s flexible linker and nose cone. Superimposition of the cryo-EM and crystal structures of TOP1ccs containing different DNA substrates illustrates the conformational plasticity of the CAP-out and linker motifs (Fig. S2), which readily adjust to accommodate DNA movement. In addition, after Gaussian smoothing of the cryo-EM map in ChimeraX, we observed density corresponding to an extended, positively charged loop from the NTD contacting the downstream DNA segment (Fig. 2c,d). This density is not clearly resolved in the original refined map, suggesting that the loop is conformationally flexible and may contribute to downstream DNA constraint through multiple, nonspecific electrostatic interactions. Mechanistically, the partitioned DNA-binding mode allows TOP1 to secure the substrate while permitting the constrained rotation required for supercoil relaxation (Fig. 2e).

Dynamic confinement of the downstream DNA by the linker, nose cone and the NTD suggest several mechanistic advantages. First, such electrostatic interactions between the downstream DNA and these accessory motifs may act as a brake during rotation, preventing uncontrolled DNA rotation that could compromise genome stability. Such rotational barriers may help TOP1 maintain a relatively constant relaxation rate despite increasing DNA torque^8^. In addition, this regulated rotation rate in cellular TOP1 likely serves to match the speed of supercoiling generation by RNA and DNA polymerases^8^. In contrast, for viral Topo IB enzymes, which lack comparable accessory motifs constraining downstream DNA, the rate and processivity of rotation are significantly more dependent on DNA torque^4^.

### Yeast TOP1 has a unique L-shaped linker encircling the DNA

Previous studies have discussed substantial differences in the length and amino acid sequence of the linker regions of human and yeast TOP1^15^. To examine whether these differences alter DNA interactions, we determined the cryo-EM structure of *S. cerevisiae* TOP1 bound to DNA and exatecan (Fig. 3a,b). Yeast and human TOP1 share the predominant cleavage site on the 40-nt DNA substrate, and the yeast cleavage complex is also stabilized by exatecan, although with slightly lower efficiency (Fig. 3c).

**Fig. 3.**
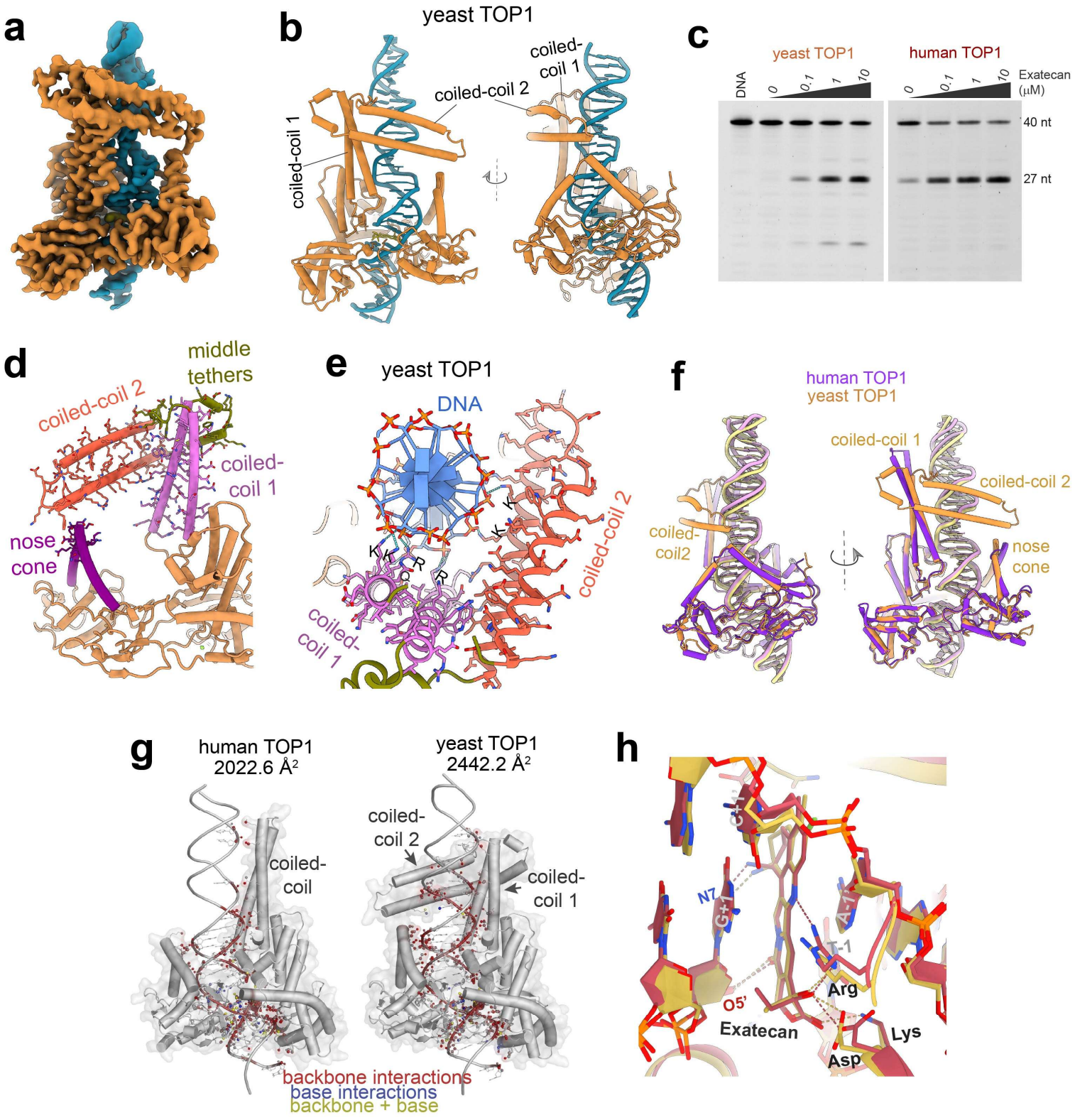
The L-shaped linker of yeast TOP1 extensively encircles downstream DNA. **a**, Cryo-EM reconstruction of the *Saccharomyces cerevisiae* TOP1cc trapped by exatecan. **b,** Atomic model of the yeast TOP1cc, highlighting the distinctive L-shaped linker composed of two coiled-coil motifs surrounding the downstream DNA. **c,** Comparison of human and yeast TOP1-mediated cleavage of the 40-nt DNA substrate in the absence or presence of exatecan (Gel images were cropped from a single gel). The dominant 27-nt cleavage product shared by both enzymes is indicated (see Fig. 1c). **d,** Architecture of the yeast TOP1 linker, comprising coiled-coil 1, coiled-coil 2 and two intervening middle-tether segments that together fold into an L-shaped structure contacting the nose cone. DNA is omitted for clarity. **e,** Yeast TOP1 linker-DNA interface. Positively charged residues from coiled-coils 1 and 2 that interact with the downstream DNA are highlighted. Interactions are indicated by light-blue dotted lines. **f,** Structural superimposition of the human and yeast TOP1ccs. **g,** Comparison of the protein-DNA interaction interfaces of human and yeast TOP1 visualized using PDIviz. Protein residues and DNA nucleotides involved in interactions are indicated by colored spheres and classified according to contacts with the DNA backbone (red), DNA bases (blue), or both (yellow). The total protein-DNA interface area is 2,442.2 Å² for yeast TOP1 and 2,022.6 Å² for human TOP1, as calculated using PDBePISA. **h,** Superimposition of the exatecan-binding sites of yeast and human TOP1. Hydrogen bonds are indicated by dashed lines.

The unique yeast TOP1 linker motif folds into two coiled-coil segments arranged in an L-shaped configuration connected by two peptide loops (middle tethers) (Fig. 3b,d). This conformation is stabilized by extensive interactions between the two coiled coils, between the middle tethers and the coiled coils, between coiled-coil 2 and the nose cone, and with the encircled downstream DNA (Fig. 3d,e). The yeast and human TOP1cc structures are largely superimposable, with conserved catalytic domains and similarly kinked downstream DNA (Fig. 3f). Yeast coiled-coil1 corresponds to the human TOP1 linker but is shorter. The major difference is the additional coiled-coil2 and the middle tethers connecting the two coiled coils.

The L-shaped linker surrounds the DNA, with both highly charged coiled-coil motifs forming salt bridges with the DNA backbone (Fig. 3e). Coiled-coil2 is positioned to further stabilize the bent DNA conformation (Fig. 3f). Consequently, yeast TOP1 forms a substantially larger DNA-protein interface (2,442.2 Å^2^) than human TOP1 (2,022.6 Å^2^) (Fig. 3g).

Regarding drug binding, exatecan exhibits nearly identical binding poses and interaction networks within the highly conserved active sites of yeast and human TOP1 (Fig. 3h vs 1k). The lower steady-state levels of yeast TOP1cc compared with human TOP1cc, both in the presence and absence of exatecan, may be attributed to subtle differences in protein conformation and rearrangements of the downstream DNA and cleavage site (Fig. S3a,b). These structural changes could alter the kinetics of DNA cleavage and religation, as well as the stability of drug binding.

### Comparing DNA relaxation kinetics of human and yeast TOP1 at the single-molecule level

To determine whether the distinct linker architectures of human and yeast TOP1 may result in different DNA relaxation kinetics, we used single-molecule magnetic tweezers (Fig. 4a) to measure DNA rotation rates, processivity (number of supercoils relaxed per cleavage-religation cycle) and religation rates of yeast TOP1 on positively and negatively supercoiled DNA under various stretching forces. We also compared these measurements with those obtained for human TOP1 at low force (0.3 pN), in this study and with previous human TOP1 data collected at higher forces (>2 pN) under comparable experimental conditions^8^.

**Fig. 4.**
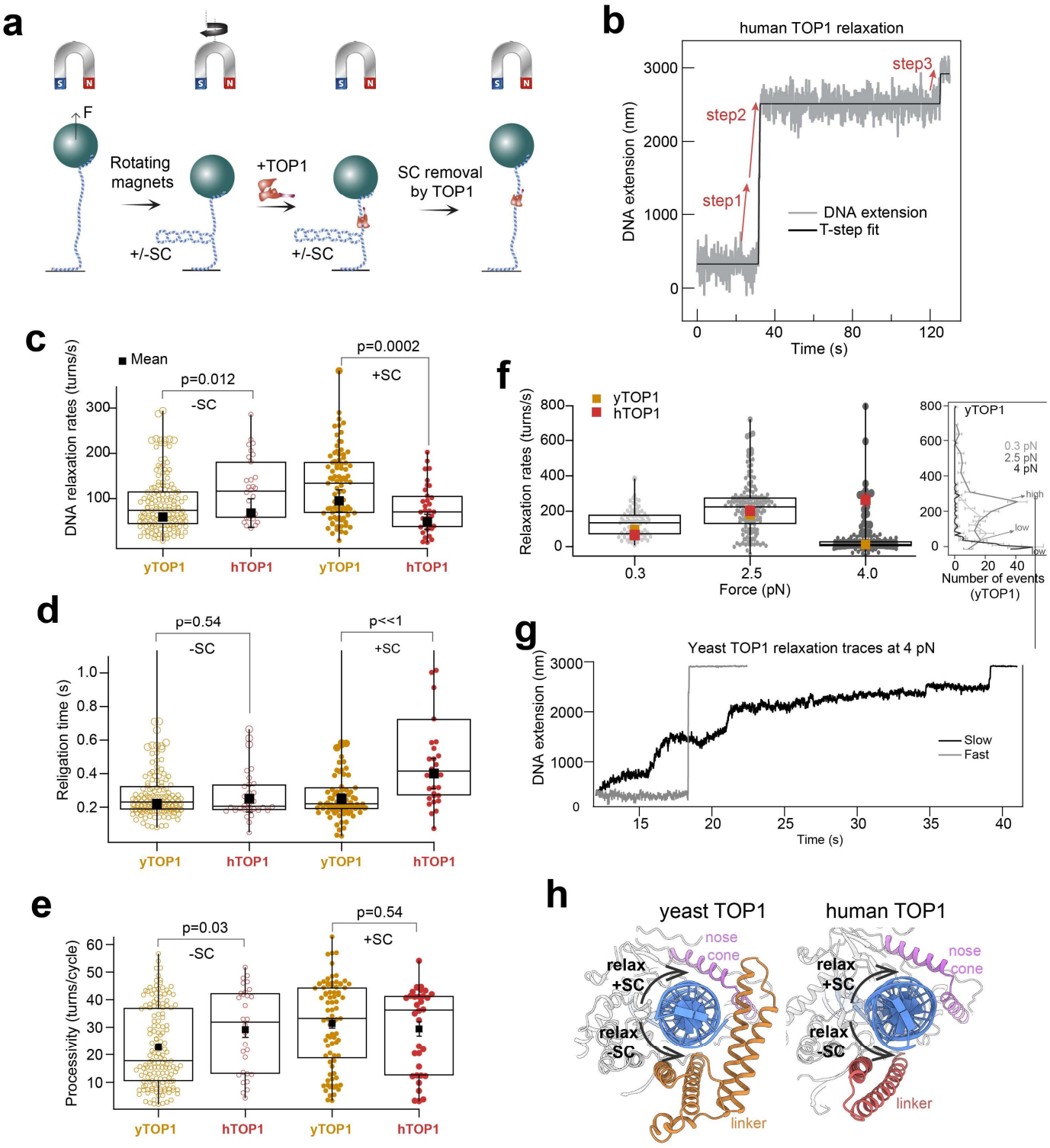
Human and yeast TOP1 with distinct linker structures exhibit direction-dependent differences in DNA rotation and religation kinetics. **a**, Magnetic-tweezers setup and representative single-molecule assay workflow for introducing positive/negative DNA supercoils (+/-SC), followed by human TOP1 binding and supercoil relaxation. A magnetic force (F) of 0.3 pN was applied to the bead to extend the 18-kb DNA molecule. b, Representative trace showing stepwise relaxation of supercoiled DNA by human TOP1. Relaxation steps were identified using T-step analysis^8^. Each rapid increase in DNA extension corresponds to processive supercoil removal during an individual TOP1 cleavage-rotation-religation cycle. c, DNA rotation rates of human and yeast TOP1 during relaxation of +SC and -SC DNA under 0.3 pN of applied force. Each point represents the rotation rate measured from an individual relaxation cycle. Black squares and error bars indicate mean ± s.e.m.; *N* denotes the number of analysed relaxation cycles. Statistical significance is indicated by *P* values. d, e, DNA religation rates and processivities, respectively, of human and yeast TOP1 during relaxation of +SC and -SC DNA under 0.3 pN of applied force. Processivity is defined as the number of supercoils removed per cleavage-rotation-religation cycle. Data are plotted as in c. f, DNA relaxation rates of yeast TOP1 at different DNA stretching forces compared with human TOP1. Relaxation rates measured from individual relaxation cycles of yeast TOP1 are shown as light and dark grey dots, with mean values at each stretching force indicated by yellow squares. The corresponding rate distributions are shown on the right. Each yeast TOP1 dataset is overlaid with the mean relaxation rates of human TOP1 (red squares with error bars) for comparison. g, A typical yeast TOP1 slow relaxation event (black) and an occasional burst event of rapid DNA relaxation (grey). h, Illustration of clockwise and counterclockwise swivelling of the downstream DNA during relaxation of +SC and -SC DNA by human and yeast TOP1. Their distinct linker architectures may impose different rotational resistances depending on the direction of DNA swivelling.

In a typical relaxation trace (Fig. 4b), TOP1 efficiently removes supercoils in discrete steps, with each step corresponding to a cleavage-rotation-religation cycle. At 0.3 pN, while the two enzymes showed similar overall relaxation behavior, several distinct kinetic features dependent on DNA supercoiling chirality were also observed. On positively supercoiled (+SC) DNA, yeast TOP1 exhibited faster DNA rotation and religation (Fig. 4c,d) while maintaining similar processivity in comparison to human TOP1 (Fig. 4e). On negatively supercoiled (-SC) DNA, yeast TOP1 showed slower rotation but a similar religation rate, resulting in lower processivity than human TOP1 (Fig. 4c-e). Interestingly, at higher forces where only positive supercoil relaxation could be measured, yeast TOP1 relaxation appeared to be hindered by force, which did not occur with human TOP1. At 2.5 pN, yeast TOP1 exhibits a bimodal mixture of low and high rotational rates (Fig. 4f). At 4 pN, most relaxation events begin with a period of very slow DNA extension increase, indicating severely hindered DNA rotation (Fig. 4g). Occasionally these slow initial relaxation periods are followed by a fast DNA extension increase to the fully relaxed state (Fig.4g).

These measurements provide several insights into the functional consequences of the different domain architectures that interact with the downstream DNA segment. First, yeast TOP1 shows different supercoil chirality-dependent relaxation characteristics compared to human TOP1, suggesting that the L-shaped yeast linker imposes a different chirality-dependent rotational control (Fig. 4h). Whereas the average negative supercoil relaxation rate is slower than the average positive supercoil relaxation rate, yeast TOP1 exhibited similar religation rates for both directions regardless of rotation rate, suggesting that the yeast linker may facilitate DNA-end realignment. However, more extensive interaction of yeast TOP1 with the downstream DNA (Fig. 3g) might also cause hinderance to DNA rotation at higher force when DNA kinking becomes energetically unfavorable. Under high stretching forces, DNA tends to straighten, potentially causing steric clashes at the interface between the downstream DNA and coiled-coil 2 (Fig. 3b). The resulting steric hindrance would decrease DNA rotation to a greater extent than the electrostatic interactions alone (Fig. 4f).

The stochastic switching between slow and fast relaxation rates of yeast TOP1 suggests the presence of an energy barrier separating the bent and straight DNA conformations. Increasing stretching force favors the straighter, more rotationally constrained conformation, consistent with the predominance of slow relaxation at 4 pN (Fig. 4f). At 2.5 pN, the energy barrier separates the slow and fast rotational states, reflected in the bimodal distribution of relaxation rates. Moreover, increasing stretching force has competing effects on DNA relaxation: the increased torque promotes DNA rotation, whereas the increased tension disfavors DNA bending and enhances steric constraints on rotation. The balance between these opposing effects may explain the maximal relaxation rate observed at approximately 2.5 pN (Fig. 4f).

### Nuclear TOP1 versus mitochondrial TOP1 (TOP1mt)

Vertebrates possess both a nuclear topoisomerase 1 (TOP1) and a mitochondrial isoform, TOP1mt^16–18^. TOP1mt plays important roles in mitochondrial DNA relaxation and genome integrity. The two paralogues likely arose from the first vertebrate whole-genome duplication^17,19^. Compared with TOP1, TOP1mt has a simpler architecture and lacks the bulky N-terminal domain. Previous studies have also revealed distinct kinetic behaviors of TOP1 and TOP1mt during DNA relaxation^8^. To define the structural basis for these differences, we determined the cryo-EM structure of the TOP1mt cleavage complex (Fig. 5a).

**Fig. 5.**
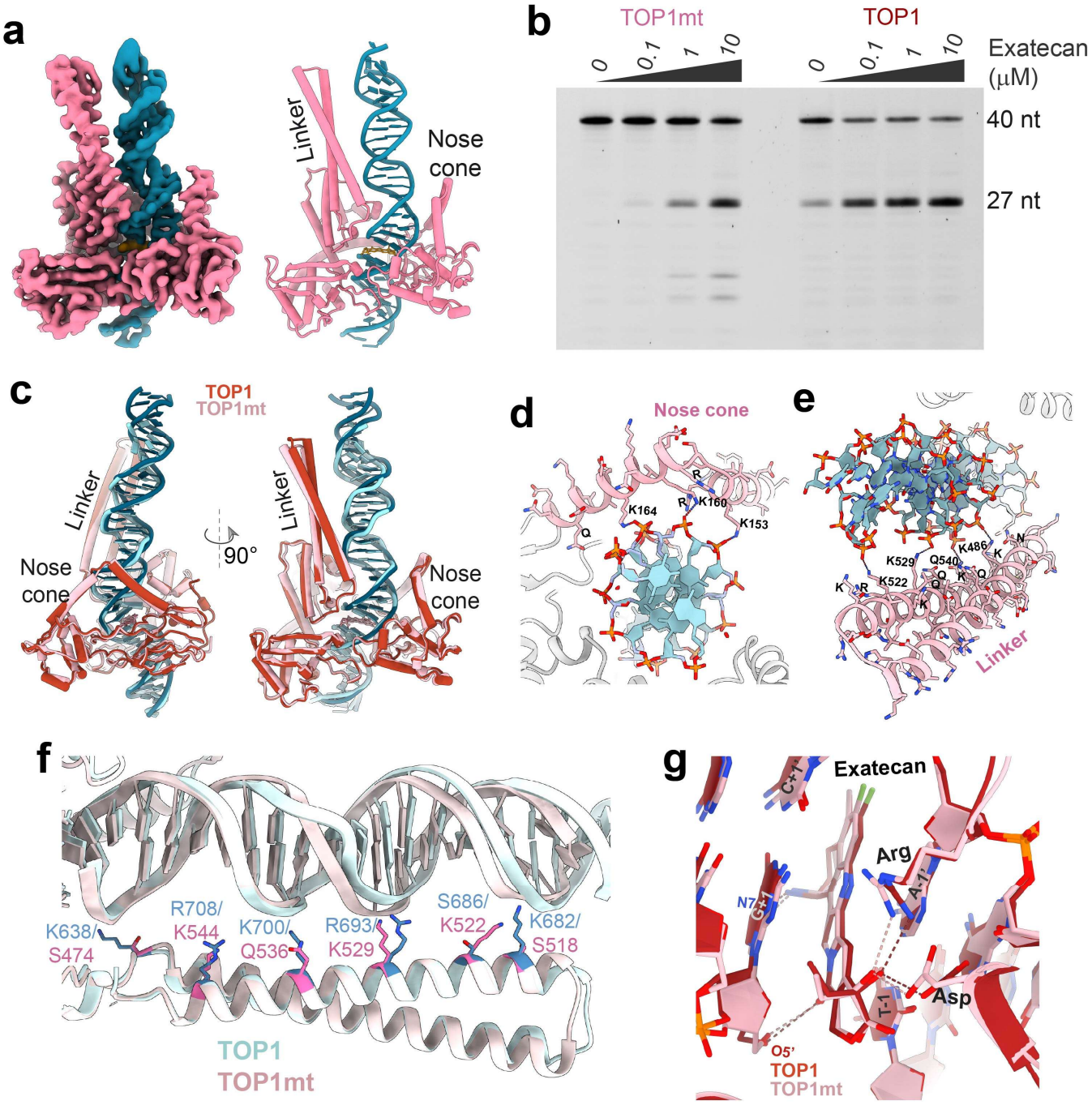
Nuclear and mitochondrial TOP1 differ in their electrostatic constraint of downstream DNA. **a**, Cryo-EM reconstruction and atomic model of the human mitochondrial TOP1 (TOP1mt) cleavage complex trapped by exatecan. **b,** Comparison of TOP1 and TOP1mt trapping on the 40-nt DNA substrate in the presence or absence of exatecan. **c,** Structural superimposition of TOP1 and TOP1mt showing nearly identical overall domain architectures. **d-e,** Interactions of DNA with the nose cone and linker motifs of TOP1mt, displayed and annotated as in Fig. 1f, g. **f,** Structural alignment of the TOP1 and TOP1mt linkers and downstream DNA. Highlighted are five positions at the DNA interface contain more basic residues in nuclear TOP1 than in TOP1mt, as well as one position (S686/K522) shows the opposite trend. **g,** Superimposition of the exatecan-binding sites of TOP1 and TOP1mt, showing drug-binding poses and interaction networks. Hydrogen bonds are indicated by dashed lines.

TOP1mt shares the preferred DNA cleavage sequence with TOP1 with lower efficiency of exatecan trapping (Fig. 5b). We used the same 40-nt DNA substrate for cryo-EM analysis and a recombinant TOP1mt construct spanning residues 47-601, approximating the mature mitochondrial protein after removal of the mitochondrial targeting sequence^16^. The structures of the two isoforms reveal nearly identical overall domain architectures (Fig. 5c) and similar downstream DNA binding constraints by the nose cone and the linker (Fig. 5d,e). Nevertheless, TOP1mt exhibits slight deviations of the downstream DNA, CAP-out domain, linker motif and active-stie geometry (Fig. S3c,d) relative to nuclear TOP1, which may contribute to the observed lower steady-state levels of cleavage complexes compared with nuclear TOP1 (Fig. 5b). The most notable difference between TOP1mt and TOP1 is at linker-DNA interface where TOP1 contains more basic residues than TOP1mt with only one position showing an opposite trend (Fig. 5f). This suggests weaker electrostatic interactions between the TOP1mt linker and the downstream DNA segment during relaxation, and less constrained DNA rotation, which is consistent with previous single-molecule studies, demonstrating that TOP1 maintains a nearly constant DNA relaxation rate, with only a moderate increase in relaxation rate as torque rises^8^, whereas TOP1mt is more torque-sensitive, exhibiting substantially increased relaxation rate and processivity with increasing torque. At the extreme of this trend, vaccinia Topo IB lacking both linker and nose cone exhibits a relaxation rate that linearly increases with DNA torque^4^.

The modestly weaker constraint on DNA rotation imposed by TOP1mt compared with nuclear TOP1 may reflect adaptation to the different topological demands of mitochondrial DNA metabolism. The considerably slower rates of mitochondrial DNA replication and transcription^20,21^ could reduce the rate of torsional stress generation, potentially allowing less restrictive control of DNA rotation during supercoil relaxation.

Superimposition of the drug-binding sites reveals a nearly identical exatecan-binding mode in the two isoforms (Fig. 5g). This structural conservation suggests that camptothecin derivatives can also poison TOP1mt, if they can be selectively delivered into the mitochondrial matrix.

### Comparison of Topo IB enzymes across eukaryotes, archaea, bacteria and viruses, from a phylogenetic perspective

The structural differences between human and yeast TOP1 prompted us to determine the evolutionary diversification of the Topo IB linkers and catalytic domains. Based on current eukaryotic phylogeny, we selected representative organisms to compare their TOP1 sequences and predicted TOP1-DNA structures (Fig. 6a-g). Among major eukaryotic lineages, animal TOP1 enzymes closely resemble human TOP1, with only minor differences in linker length (Fig. 6b). Plant TOP1 enzymes retain the conserved fold but contain an additional loop extending from the coiled-coil motif that appears to contact DNA through positively charged residues (Fig. 6c). Red algae (Rhodophyta) represent a very ancient eukaryotic lineage that predates the emergence of land plants and animals^22^. TOP1 enzymes in red algae possess a longer linker with an extended DNA-contacting loop resembling the yeast coiled-coil 2 motif (Fig. 6d). These observations suggest that ancestral eukaryotic TOP1 may have possessed a relatively long linker, which progressively shortened during the evolution of plants and animals. In fungi, by contrast, the linker appears to have undergone further elongation and structural organization, as observed in yeast and mold TOP1s (Fig. 6e).

**Fig. 6.**
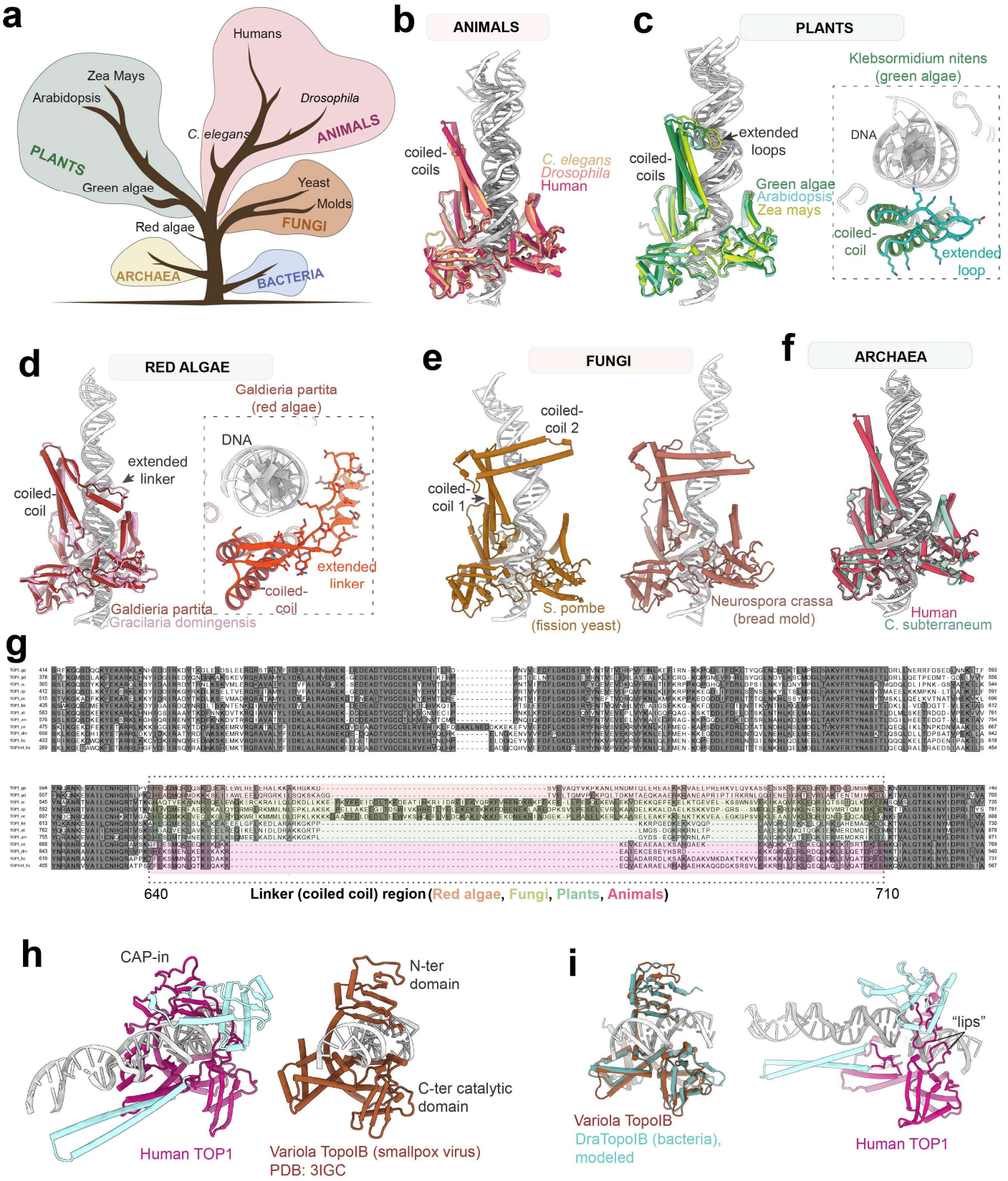
Evolutionary diversification of the Topo IB linker motifs. **a**, Schematized phylogenetic tree showing the relationships among eukaryotic, archaeal, and bacterial lineages. Representative species selected for structural comparison of Topo IB enzymes are indicated. **b,** Predicted structures of representative animal TOP1-DNA complexes aligned with the cryo-EM structure of human TOP1-DNA. **c,** Superposition of representative plant TOP1 structures, highlighting an additional positively charged loop extending from the linker region. **d,** Representative red-algal TOP1 structures showing elongated linker architectures. **e,** Representative fungal TOP1 structures displaying a conserved L-shaped linker architecture. **f,** Structure of a representative hyperthermophile archaeal Topo IB compared to human TOP1, showing the conserved catalytic domains with a shortened linker. **g,** Sequence alignment of representative Topo IB proteins shown in **b-e**, highlighting the highly variable linker regions. **h,** Structural comparison of viral Topo IB with human TOP1. The C-terminal catalytic domain and N-terminal DNA-binding region of the viral enzyme are indicated. **i,**Superposition of representative viral and bacterial Topo IB structures (left). Both lack the additional peptide “lips” that contribute to complete DNA encirclement in human TOP1 (right).

Outside eukaryotes, Topo IB enzymes are found only in subsets of archaeal, bacterial and viral species. Hyperthermophilic archaeal Topo IB proteins resemble eukaryotic enzymes but with much shorter linker motif^23^ (Fig. 6f), consistent with the compact protein folding in hyperthermophiles associated with their adaptation to extreme temperatures^24^. Bacteria and viruses are thought to have evolved their Topo IB from eukaryotic enzymes through horizontal gene transfer^25–28^. They retain a minimalist clamp architecture comprising the conserved C-terminal catalytic domains and an N-terminal DNA-binding domain. The latter structurally resembles the CAP-in motif of human TOP1 (Fig. 6h,i), both insert into the DNA major groove with DNA clamping upon substrate binding^27,29^. Unlike human TOP1, bacterial and viral Topo IB enzymes lack the additional peptide loops (“lips”) allowing the enzymes to fully encircle DNA (Fig. 6i).

Overall, these comparisons demonstrate that the Topo IB enzymes across different species all share the conserved catalytic core resembling tyrosine recombinases, such as Cre^30,31^, which has suggested that these two enzyme families share a common evolutionary origin. Evolutionary diversification of the protein architecture surrounding this conserved core, such as the linker domain, has contributed to the functional specialization of these enzymes.

## Discussion

Our cryo-EM structures provide a mechanistic framework for understanding how TOP1 achieves controlled DNA rotation during supercoil relaxation. A defining feature of the TOP1 cleavage complex is the pronounced DNA kink at the cleavage site, which differs substantially from the straight DNA in previous crystal structures. Together with the asymmetric interactions of TOP1 with the upstream and downstream DNA segments, our structures support a model of tilted-axis DNA rotation coupled to partitioned DNA constraint. In this model, the downstream duplex swivels along a tilted axis while remaining dynamically constrained by the linker, nose cone, and part of the N-terminal domain, whereas the upstream DNA remains tightly clamped and covalently bound within the conserved catalytic core. This spatial partitioning permits substantial movement of the downstream duplex while minimizing perturbation of the upstream DNA-protein interface and preserving the active-site geometry required for efficient religation.

Beyond regulating DNA rotation, the constraint of downstream DNA by the linker, nose cone, and N-terminal domain may also serve an important protective function. These accessory motifs may form a structural barrier around the TOP1-mediated DNA break, limiting its access by nucleases or inappropriate recruitment of DNA-repair factors. Such protection may be particularly important when a TOP1cc forms on the leading-strand template ahead of a replication fork (Fig. 7a)^32^. Without this protection, collision with the advancing replication machinery could convert the transient and reversible TOP1-mediated break into irreversible DNA damage. By spatially separating the replication machinery from the cleavage site, the linker, nose cone, and NTD may provide a protective buffer that reduces the risk of DNA-end loss and replication-fork collapse (Fig. 7b)^32^.

**Fig. 7.**
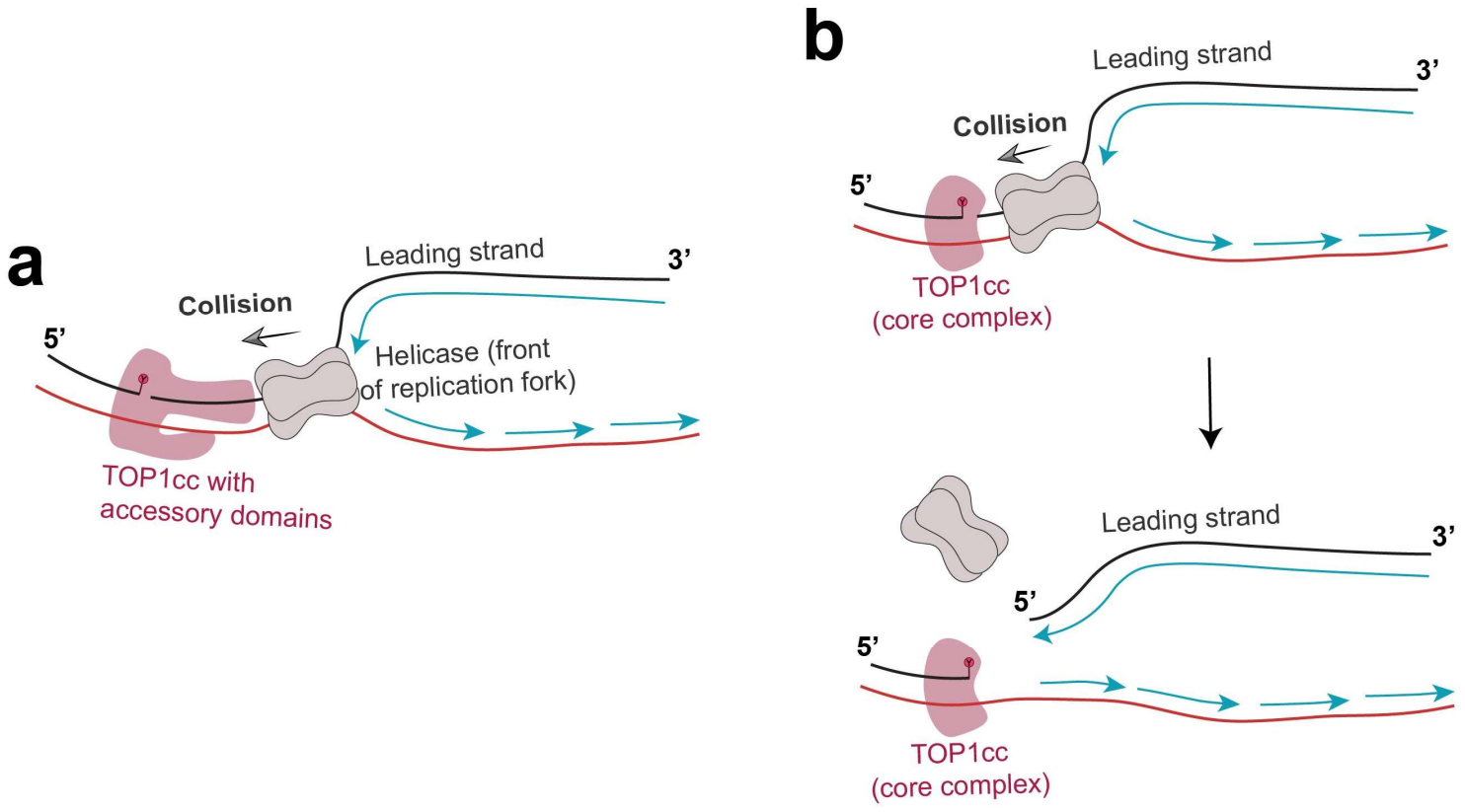
DNA-end protective function of the TOP1 accessory domains. **a**, Scheme illustrating the proposed DNA-end protective role of the accessory DNA-binding domains, including the linker, nose cone and N-terminal domain. When a transient TOP1 cleavage complex (TOP1cc) forms ahead of an advancing replication fork, the linker, nose cone and NTD shield the DNA downstream of the cleavage site, spatially separating the transient TOP1-mediated DNA break from the replication machinery. **b,** In the absence of these regulatory domains, reduced protection of the DNA break increases the risk of DNA-end loss and replication-fork collapse.

The observed kinked DNA conformation also provides a structural perspective on the sequence preferences of TOP1. The DNA substrate used in our cryo-EM analyses contains a TG dinucleotide at the human TOP1 cleavage site, flanked by AT-rich sequences. Notably, AT-rich DNA containing TG/TA at the cleavage site appears to represent a preferred sequence for human TOP1 action and is shared by several previously optimized TOP1 cleavage substrates^5,33–36^. If TOP1 binding bends DNA before cleavage, this sequence preference may partly reflect intrinsic DNA bendability. Indeed, TG/CA and TA are among the pyrimidine-purine dinucleotide steps that exhibit a high degree of freedom for base-pair step rotation (roll deformation)^37,38^, making them more readily kinked by TOP1. The flexible AT-rich sequence particularly downstream of the cleavage site may further facilitate DNA bending and alignment with the linker motif. In addition, TOP1 strongly favors a thymine at the -1 position upon DNA binding and catalysis, because it forms a hydrogen bond with K532^5^. In one study, except for the conserved T-1 at TOP1 cleavage site, the G+1/A+1 is less dominant in the absence of drug^36^, which may reflect an interesting observational bias. Drug-free mapping tends to over-represent sites with slow religation, that is, sites characterized by fast cleavage but slow religation, while under-sampling sites with both fast cleavage and fast religation. By stabilizing the cleavage complex, CPT may reduce this bias and enable the detection of TOP1-preferred cleavage sites independent of religation rates.

Our observed DNA-binding mode also suggests that TOP1 binding to supercoiled DNA may be energetically more favorable, as supercoiling can promote local DNA deformations compatible with the bent conformation observed in our structures. This provides a potential structural explanation for the previously proposed preferential binding of TOP1 to supercoiled DNA^39,40^.

## Methods

### Protein cloning, expression, and purification

DNA sequences encoding full-length human TOP1 (residues 1-765aa) and yeast TOP1 (1-769aa) were cloned into the pLEXm expression vector with an N-terminal His₈-MBP tag. Human and yeast TOP1 recombinant proteins were expressed by transient transfection of the corresponding plasmids into HEK293T cells. Cell transfection, harvesting, lysis, affinity purification, and subsequent size-exclusion chromatography (SEC) were performed as described previously^41,42^. Purified human TOP1mt was a gift from George T. Lountos (NCI Frederick).

### TOP1 cleavage assays

TOP1 cleavage assays were performed using a 40-nt DNA substrate containing a dominant TOP1 cleavage site (5′-TAGGATTGTTGTGAATAGTGACACGAACTGTAGGTATAGT-3′). The cleavage strand was labeled with Cy3 at its 3′ end. Cleavage reactions were carried out in a total volume of 20 μl containing 25 mM Tris-HCl (pH 7.5), 0.1 M KCl, 1 mM MgCl₂, 2 mM DTT, 80 nM Cy3-labeled dsDNA, and 180 nM purified human TOP1, TOP1mt or yeast TOP1, with indicated exatecan concentration. Reactions were incubated at 25°C for 25 min and terminated by addition of an equal volume (20 μl) of 2X formamide loading buffer containing 10 mM EDTA, 0.025% bromophenol blue, 0.025% xylene cyanol FF, and 0.2% SDS in formamide. Samples were heated at 95°C for 2 min and separated by denaturing PAGE using an 18% polyacrylamide gel containing 7 M urea. Cy3-labeled DNA substrate and products were visualized using a GE Typhoon phosphorimager.

### Cryo-EM sample preparation and vitrification

For cryo-EM experiments, human TOP1, TOP1mt or yeast TOP1 was mixed with an equimolar amount of the 40-nt DNA substrate. Complexes were assembled for 20 min at room temperature in buffer containing 25 mM Tris-HCl (pH 7.5), 0.1 M KCl, 1 mM MgCl₂, 0.1% octyl β-D-glucopyranoside, 2 mM TCEP, and 2% glycerol. Final concentrations were 20 μM TOP1, 20 μM DNA, and 40 μM exatecan. Cryo-EM grids were prepared using a Vitrobot Mark IV (FEI) maintained at 4°C and 100% humidity. Quantifoil R1.2/1.3, 300-mesh copper grids were plasma-treated using a PELCO easiGlow before sample application. A 3 μl aliquot of the assembled complex was applied to each grid, followed by a 2 s wait time and 2.5 s blotting. Grids were then immediately plunge-frozen in liquid ethane.

### Cryo-EM data collection, image processing, and model building

Cryo-EM datasets were collected using either a Titan Krios microscope (Thermo Fisher Scientific) operated at 300 kV and equipped with a K2 Summit direct electron detector (Gatan), or a Talos Arctica microscope (Thermo Fisher Scientific) operated at 200 kV and equipped with a K3 direct electron detector (Gatan). Both microscopes were equipped with a Gatan BioQuantum energy filter. Movies were acquired in counting mode at a super-resolution pixel size of 0.415 Å, corresponding to a physical pixel size of 0.83 Å, with defocus values ranging from -0.8 to -2.4 μm. Each movie consisted of 40–50 frames collected over approximately 2.5 s, with a total electron exposure of approximately 46-54.4 e⁻/Å².

Image processing was performed in cryoSPARC v4.2. Raw movies were subjected to beam-induced motion correction using Patch Motion Correction and binned to a pixel size of 0.83 Å. CTF parameters were estimated using Patch CTF. Micrographs with estimated CTF resolutions better than 7 Å were retained for subsequent analysis. Particles were initially identified using Blob Picker and evaluated with Inspect Picks before extraction. Extracted particles underwent two rounds of 2D classification, and classes displaying well-defined protein-complex features and diverse particle orientations were selected for ab initio 3D reconstruction, followed by heterogeneous refinement and non-uniform (NU) refinement to obtain the final cryo-EM reconstructions (Fig. S4-6). Final maps were further sharpened using DeepEMhancer.

For atomic model building, the crystal structure of TOP1-topotecan (PDB 1K4T) was used as an initial template. The model was rigid-body fitted into the cryo-EM density using UCSF Chimera and subsequently adjusted manually in Coot. Restraint dictionaries for ligand exatecan were generated using the Grade2 web server. Complete TOP1-DNA-drug models were iteratively refined and validated using Phenix and Coot.

### Single molecule experimental procedures

18kb “coilable” DNA molecules were prepared using PCR oligos and templates, as listed in Table S1. The DNA molecules and samples used in the DNA supercoil relaxation assay were prepared similarly as previously described^8^. In brief, a mixture containing 0.1 fmole of 18kb DNA and 32 ng of anti-digoxigenin in 40 µl of 1x PBS was introduced into a sample cell containing a low concentration of stuck beads and incubated overnight at 4°C. After incubation, unbound DNA was removed by washing with 1 ml of wash buffer (WB), composed of 1x PBS, 0.1 mM EDTA, and 0.1% w/v BSA. Next, 10 µl of 0.1% w/v streptavidin-coated magnetic beads (MyOne Invitrogen) suspended in WB were added to the sample. The beads were allowed to tether for 1 hour, followed by another wash with 1 ml of WB. Once a coilable DNA substrate was identified by observing DNA extension reduction upon magnetic bead rotation, the chamber was washed with 200 µl of topoisomerase buffer. The buffer consisted of 20 mM Tris (pH 7.4), 150 mM KCl, 1 mM MgCl_2_, 0.1 mM EDTA, 0.01% Tween-20, 0.01% w/v BSA, and 1 mM DTT. Topoisomerase was then added at a concentration of 200 pM in 200 µl of topoisomerase buffer. Topoisomerase activity was monitored by tracking the height of the tethered bead at a 200 Hz sample rate. The position of a stuck bead was also tracked to actively correct for sample cell drift^43,44^. Data traces were analyzed using a custom-written step-finding program^45^.

## Acknowledgements

Cryo-EM data were collected at the Center for Structural Biology cryo-EM facility (NCI Frederick), NICE-NIH Intramural Cryo-EM Consortium, and the MICEF Cryo-EM Facility. We thank Dan Shi, Mi Li, Rick Huang, Haotian Lei, Yanxiang Cui, Huaibin Wang, and Ulrich Baxa for assistance with cryo-EM data collection. We thank George T. Lountos (NCI Frederick) for providing high-quality TOP1mt recombinant protein which we used for cryo-EM sample preparation. This work was supported by the Fondation pour la Recherche Médicale (AJE202512051057) to X.Y., Center for Cancer Research, NIH (Z01-BC006161) to Y.P., and NHLBI intramural program of the NIH (ZIA-HL001056-05) to K.C.N.

## Supplementary Materials for

**Suppl Fig. S1.**
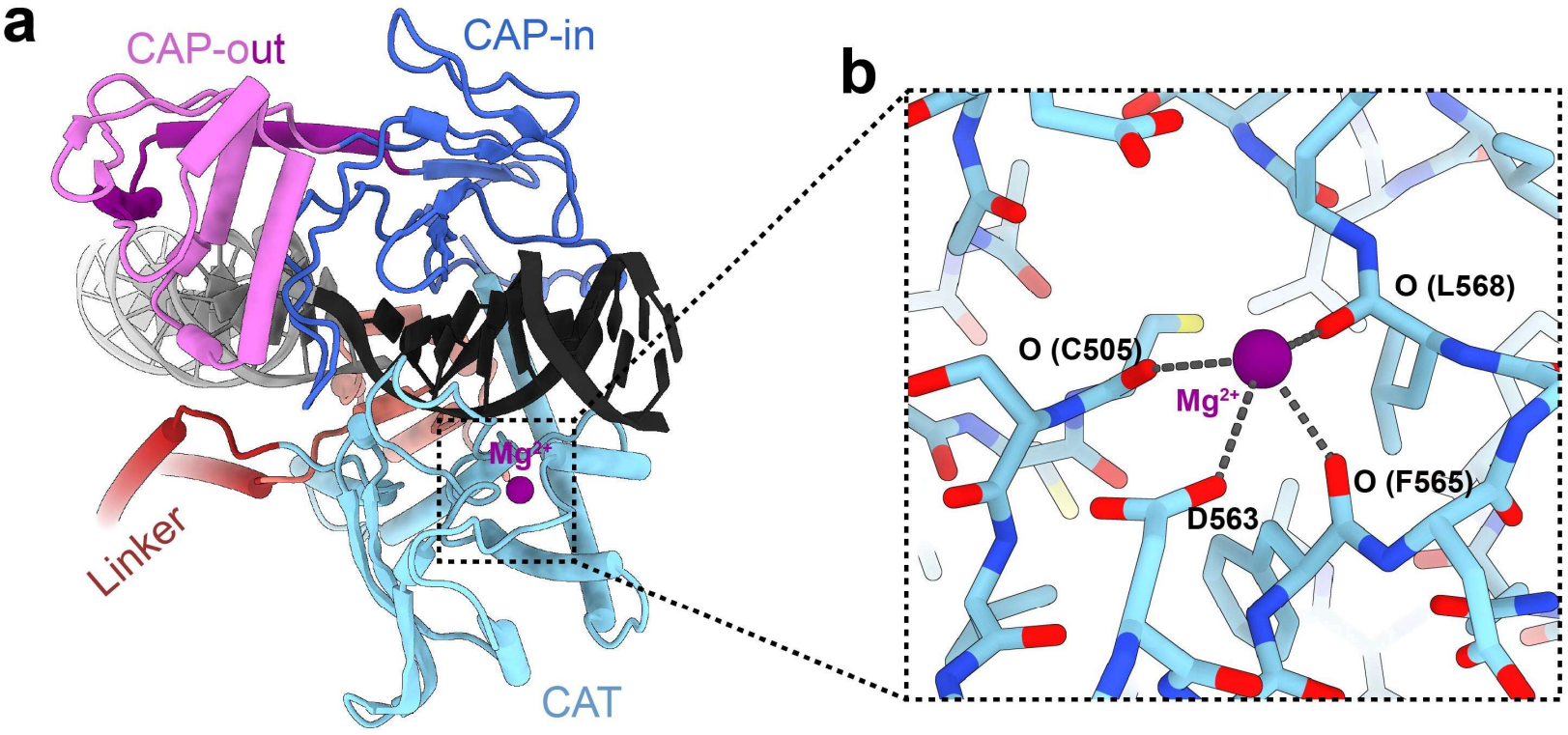
A Mg²⁺ ion coordinated by two peptide loops in the TOP1 catalytic domain. **a**, Overall structure of TOP1 showing the domain organization and Mg²⁺-binding site (purple sphere). TOP1 domains and DNA are colored as in Fig. 1d,e. **b,** Close-up views of the Mg²⁺-binding site. Mg²⁺ is coordinated by sidechain and backbone carbonyl oxygen atoms from four amino acid residues located in two adjacent peptide loops (highlighted).

**Suppl Fig. S2.**
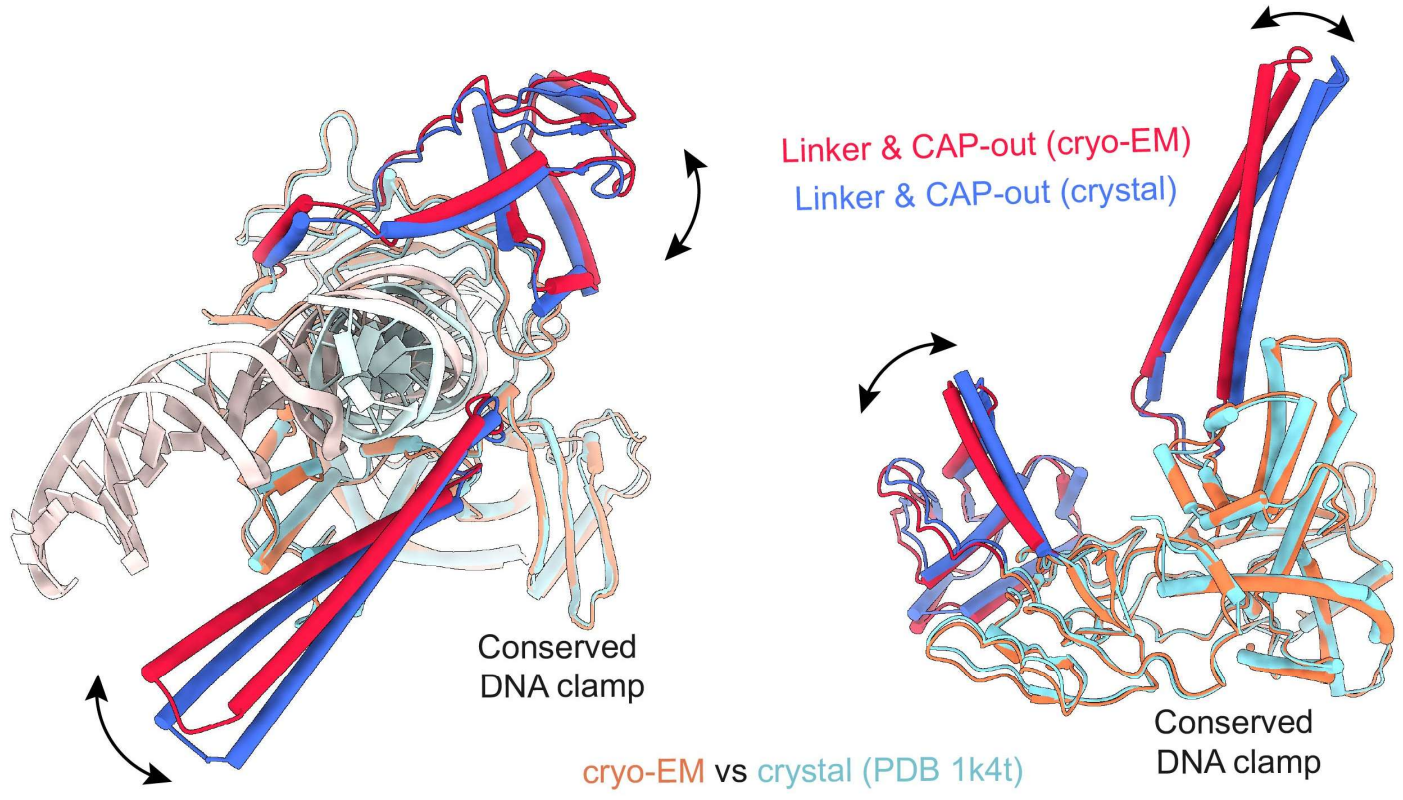
Conformational plasticity of the CAP-out and linker motifs accommodates distinct DNA conformations. Superimposition of the cryo-EM and crystal (PDB 1K4T) structures of human TOP1 cleavage complex, shown from different viewing angles with or without the DNA displayed. The cryo-EM structure is colored light and dark red, and the crystal structure light and dark blue.

**Suppl Fig.S3.**
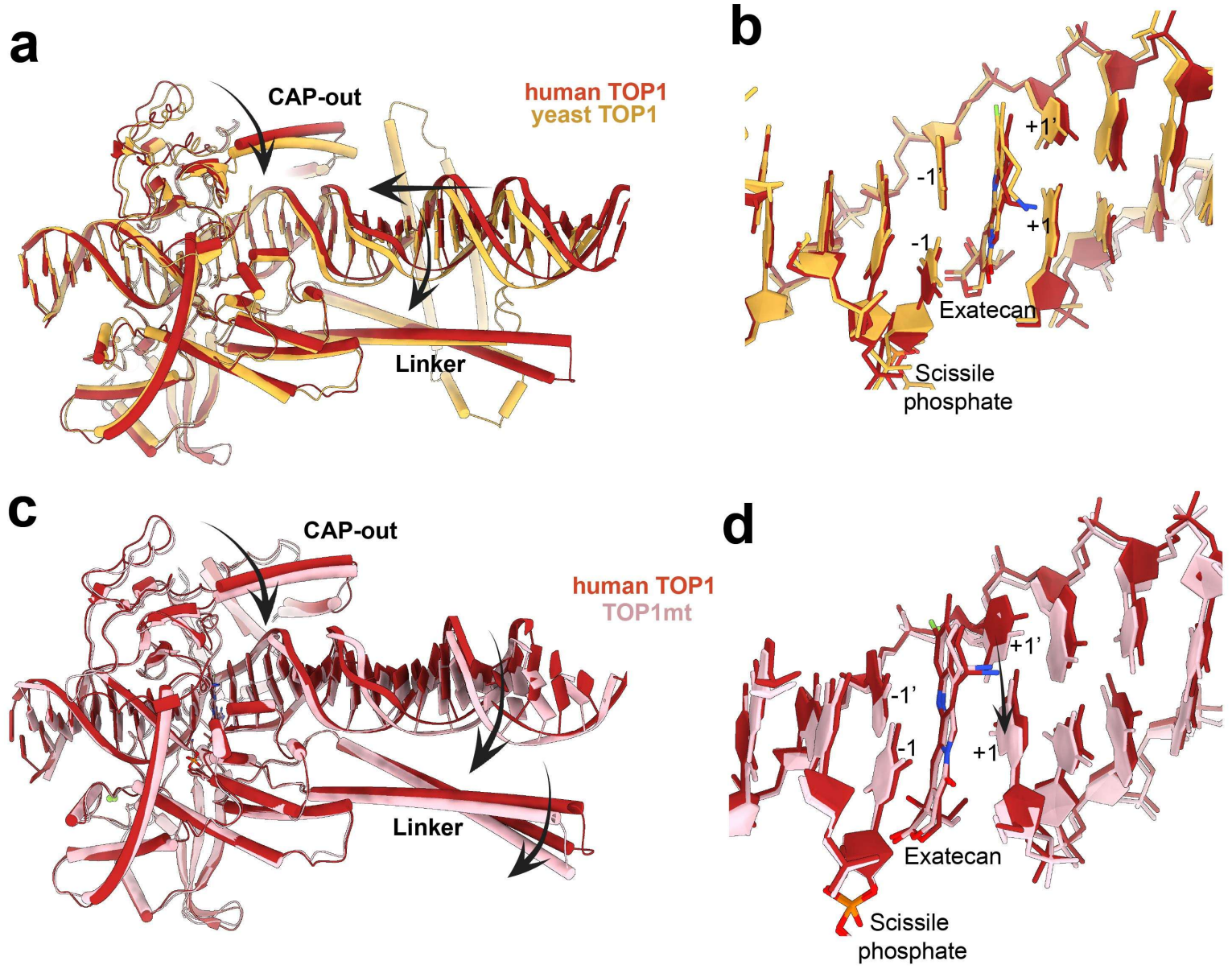
Structural differences in exatecan-stabilized cleavage complexes of human nuclear TOP1, TOP1mt, and yeast TOP1. **a**, Structural comparison of exatecan-stabilized cleavage complexes of human and yeast TOP1, highlighting displacement of the CAP-out domain and DNA, and the more compact, slightly overwound conformation of downstream DNA in yeast TOP1. **b,** Close-up view of the exatecan-binding site in human and yeast TOP1, showing subtle differences in the relative spatial arrangement of exatecan and adjacent DNA bases that may affect drug-DNA stacking interactions and hydrogen bonding. **c,** Structural superimposition of exatecan-stabilized cleavage complexes of human nuclear TOP1 and TOP1mt. Arrows highlight differences in the positioning of downstream DNA, the CAP-out domain, and the linker motif. **d,** Close-up view of the DNA cleavage site in human nuclear TOP1 and TOP1mt, showing shifts in downstream DNA base-pair positioning, including the +1 base pair (arrow).

**Suppl Fig. S4.**
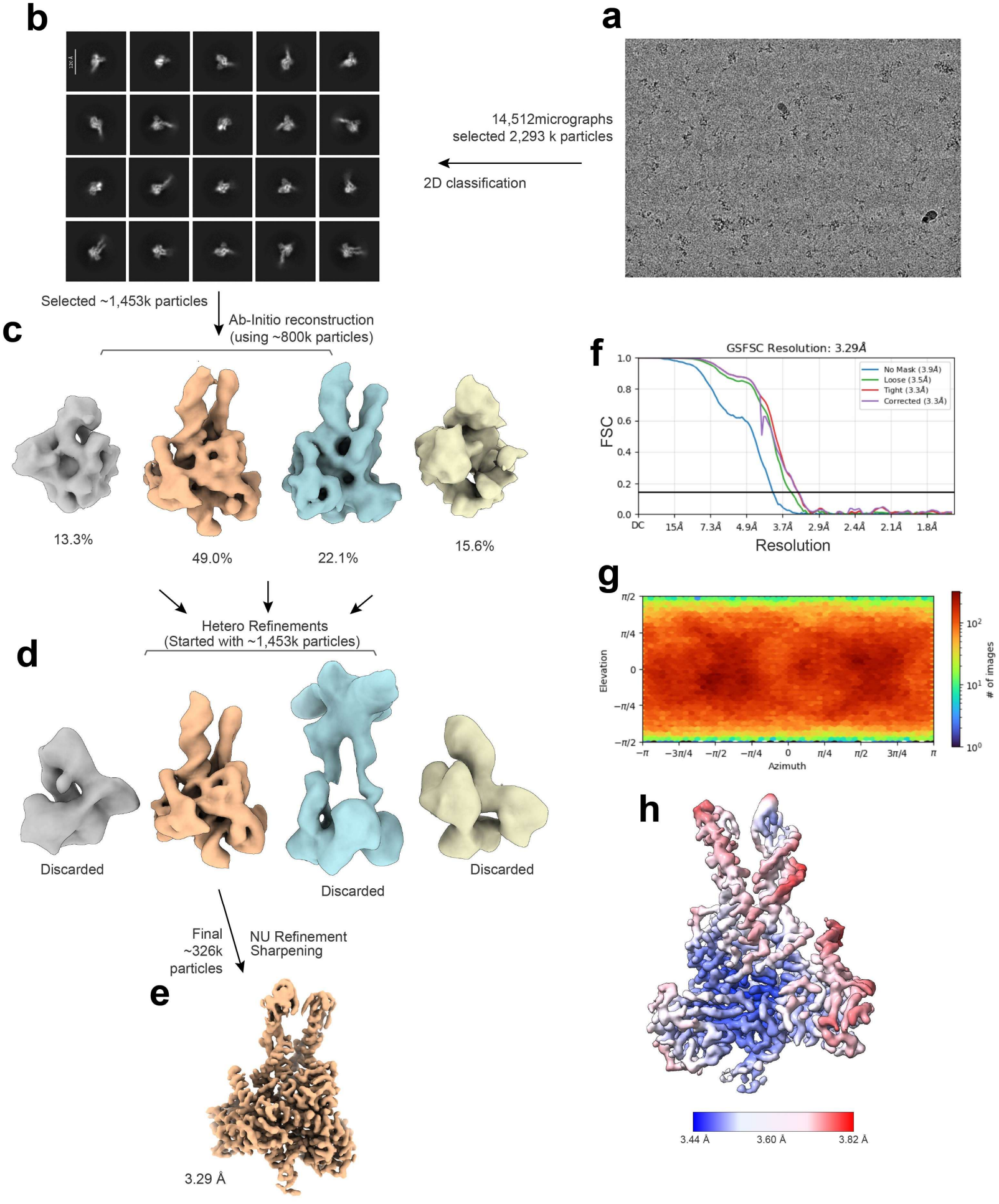
Cryo-EM structure determination of the exatecan-bound human nuclear TOP1 DNA cleavage complex. **a-e**, Cryo-EM data-processing workflow for the TOP1cc-exatecan complex in cryoSPARC. **f**, Fourier shell correlation (FSC) curve for the final map, calculated after the map refinement shown in **e**. The gold-standard FSC 0.143 cutoff is indicated. **g**, Heatmap showing the angular distribution of particles contributing to the final reconstruction. **h**, Local resolution distributions of the cryo-EM map. The color scale below indicates the corresponding local resolution values.

**Suppl Fig. S5.**
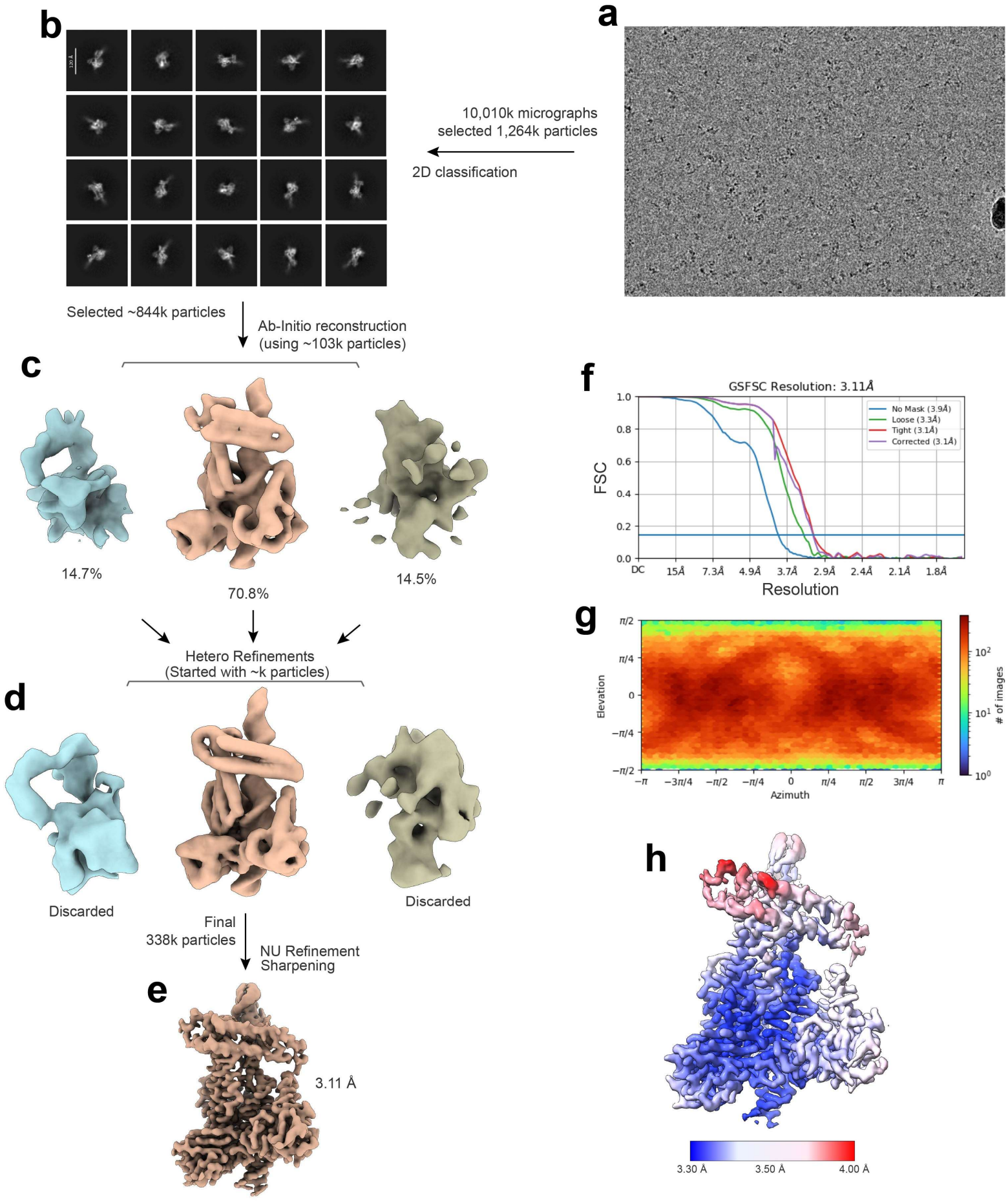
Cryo-EM structure determination of the exatecan-bound yeast TOP1 DNA cleavage complex. **a-e**, Cryo-EM data-processing workflow for the yeast TOP1cc-exatecan complex in cryoSPARC. **f**, Fourier shell correlation (FSC) curve for the final map, calculated after the map refinement shown in **e**. The gold-standard FSC 0.143 cutoff is indicated. **g**, Heatmap showing the angular distribution of particles contributing to the final reconstruction. **h**, Local resolution distributions of the cryo-EM map. The color scale below indicates the corresponding local resolution values.

**Suppl Fig. S6.**
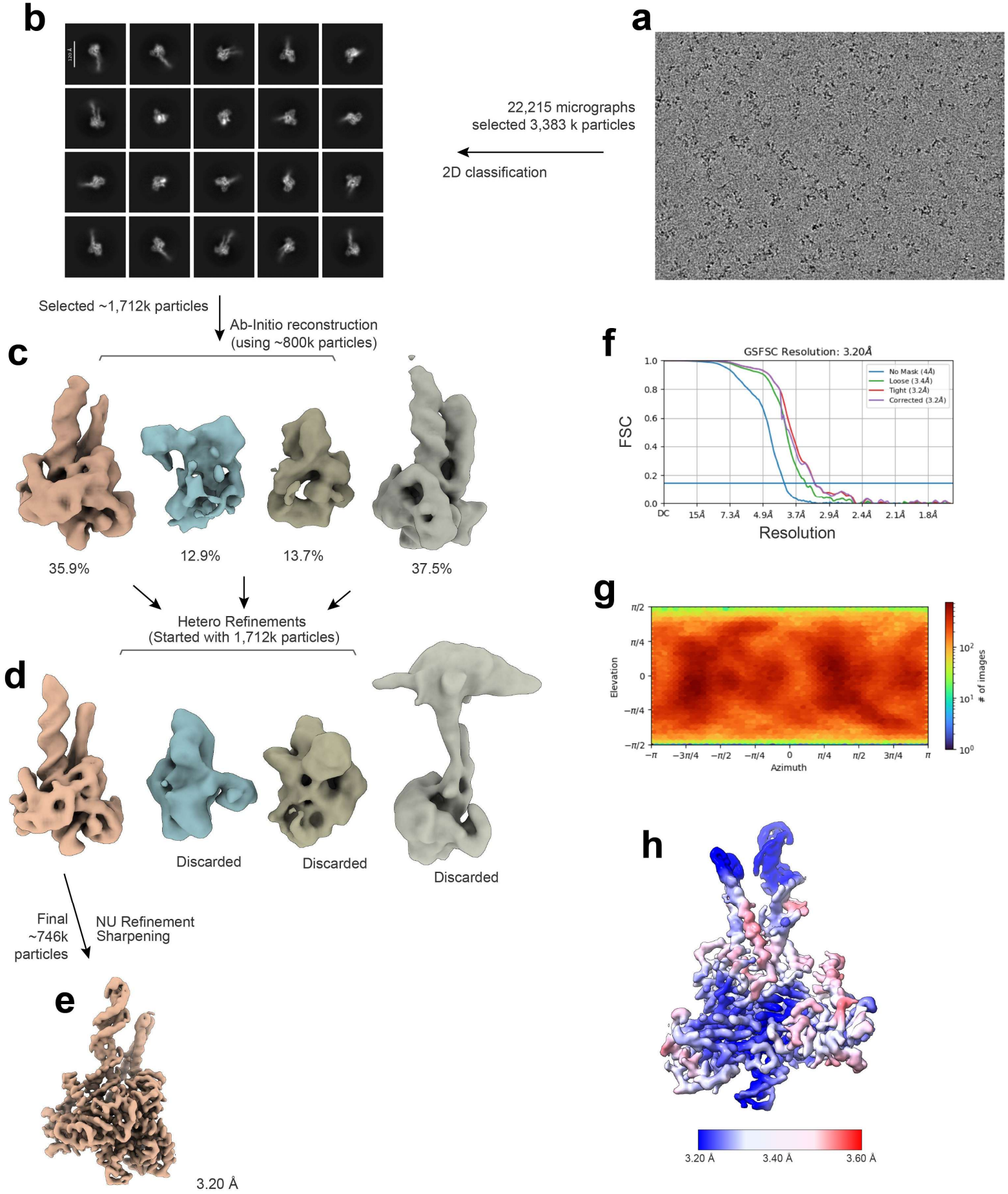
Cryo-EM structure determination of the exatecan-bound human TOP1mt DNA cleavage complex. **a-e**, Cryo-EM data-processing workflow for the TOP1mtcc-exatecan complex in cryoSPARC. **f**, Fourier shell correlation (FSC) curve for the final map, calculated after the map refinement shown in **e**. The gold-standard FSC 0.143 cutoff is indicated. **g**, Heatmap showing the angular distribution of particles contributing to the final reconstruction. **h**, Local resolution distributions of the cryo-EM map. The color scale below indicates the corresponding local resolution values.

**Table S1:**
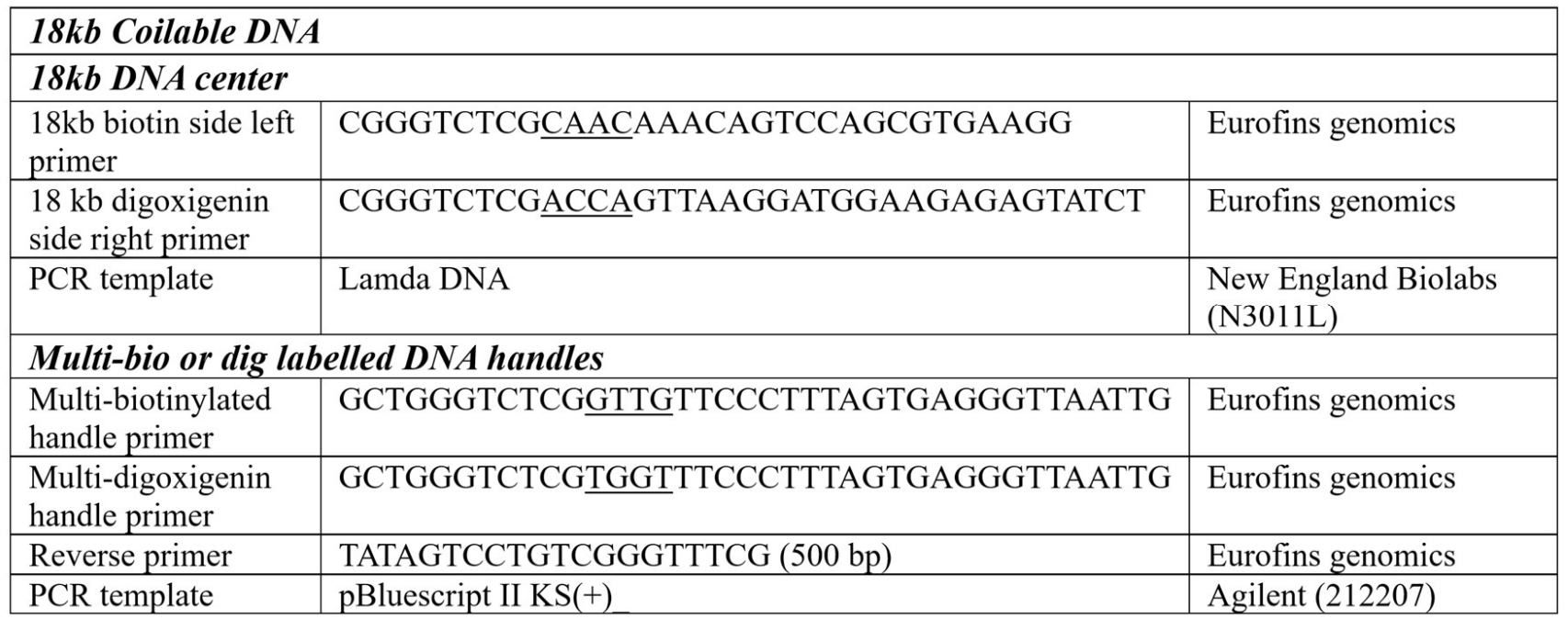
list of DNA oligos and PCR templates used for generating substrates for single-molecule tests.

## Reference

1. McKie, S.J., Neuman, K.C. & Maxwell, A. DNA topoisomerases: Advances in understanding of cellular roles and multi-protein complexes via structure-function analysis. Bioessays 43, e2000286 (2021).

2. Pommier, Y., Nussenzweig, A., Takeda, S. & Austin, C. Human topoisomerases and their roles in genome stability and organization. Nat Rev Mol Cell Biol 23, 407–427 (2022).

3. Stewart, L., Redinbo, M.R., Qiu, X., Hol, W.G. & Champoux, J.J. A model for the mechanism of human topoisomerase I. Science 279, 1534–41 (1998).

4. Koster, D.A., Croquette, V., Dekker, C., Shuman, S. & Dekker, N.H. Friction and torque govern the relaxation of DNA supercoils by eukaryotic topoisomerase IB. Nature 434, 671–4 (2005).

5. Redinbo, M.R., Stewart, L., Kuhn, P., Champoux, J.J. & Hol, W.G. Crystal structures of human topoisomerase I in covalent and noncovalent complexes with DNA. Science 279, 1504–13 (1998).

6. Staker, B.L. et al. The mechanism of topoisomerase I poisoning by a camptothecin analog. Proc Natl Acad Sci U S A 99, 15387–92 (2002).

7. Sari, L. & Andricioaei, I. Rotation of DNA around intact strand in human topoisomerase I implies distinct mechanisms for positive and negative supercoil relaxation. Nucleic Acids Res 33, 6621–34 (2005).

8. Seol, Y., Zhang, H., Pommier, Y. & Neuman, K.C. A kinetic clutch governs religation by type IB topoisomerases and determines camptothecin sensitivity. Proc Natl Acad Sci U S A 109, 16125–30 (2012).

9. Losasso, C. et al. Alterations in linker flexibility suppress DNA topoisomerase I mutant-induced cell lethality. J Biol Chem 282, 9855–9864 (2007).

10. Fiorani, P. et al. Evidence of the crucial role of the linker domain on the catalytic activity of human topoisomerase I by experimental and simulative characterization of the Lys681Ala mutant. Nucleic Acids Res 37, 6849–58 (2009).

11. Jo, U. et al. TOP1-DNA Trapping by Exatecan and Combination Therapy with ATR Inhibitor. Mol Cancer Ther 21, 1090–1102 (2022).

12. Staker, B.L. et al. Structures of three classes of anticancer agents bound to the human topoisomerase I-DNA covalent complex. J Med Chem 48, 2336–45 (2005).

13. Marchand, C. et al. A novel norindenoisoquinoline structure reveals a common interfacial inhibitor paradigm for ternary trapping of the topoisomerase I-DNA covalent complex. Mol Cancer Ther 5, 287–95 (2006).

14. Nelson, P. Transport of torsional stress in DNA. Proc Natl Acad Sci U S A 96, 14342–7 (1999).

15. Wright, C.M., van der Merwe, M., DeBrot, A.H. & Bjornsti, M.A. DNA topoisomerase I domain interactions impact enzyme activity and sensitivity to camptothecin. J Biol Chem 290, 12068–78 (2015).

16. Zhang, H. et al. Human mitochondrial topoisomerase I. Proc Natl Acad Sci U S A 98, 10608–13 (2001).

17. Zhang, H., Meng, L.H., Zimonjic, D.B., Popescu, N.C. & Pommier, Y. Thirteen-exon-motif signature for vertebrate nuclear and mitochondrial type IB topoisomerases. Nucleic Acids Res. 32, 2087–92 (2004).

18. Zhang, H. et al. Increased negative supercoiling of mtDNA in TOP1mt knockout mice and presence of topoisomerases IIalpha and IIbeta in vertebrate mitochondria. Nucleic Acids Res 42, 7259–67 (2014).

19. Moreira, F., Arenas, M., Videira, A. & Pereira, F. Evolution of TOP1 and TOP1MT Topoisomerases in Chordata. J Mol Evol 91, 192–203 (2023).

20. McShane, E. & Churchman, L.S. Central dogma rates in human mitochondria. Hum Mol Genet 33, R34–R41 (2024).

21. Korhonen, J.A., Pham, X.H., Pellegrini, M. & Falkenberg, M. Reconstitution of a minimal mtDNA replisome in vitro. EMBO J 23, 2423–9 (2004).

22. Borg, M. et al. Red macroalgae in the genomic era. New Phytol 240, 471–488 (2023).

23. Takahashi, D.T. et al. Topoisomerase I (TOP1) dynamics: conformational transition from open to closed states. Nat Commun 13, 59 (2022).

24. Reed, C.J., Lewis, H., Trejo, E., Winston, V. & Evilia, C. Protein adaptations in archaeal extremophiles. Archaea 2013, 373275 (2013).

25. Forterre, P., Gribaldo, S., Gadelle, D. & Serre, M.C. Origin and evolution of DNA topoisomerases. Biochimie 89, 427–46 (2007).

26. Brochier-Armanet, C., Gribaldo, S. & Forterre, P. A DNA topoisomerase IB in Thaumarchaeota testifies for the presence of this enzyme in the last common ancestor of Archaea and Eucarya. Biol Direct 3, 54 (2008).

27. Krogh, B.O. & Shuman, S. A poxvirus-like type IB topoisomerase family in bacteria. Proc Natl Acad Sci U S A 99, 1853–8 (2002).

28. Redinbo, M.R., Champoux, J.J. & Hol, W.G. Structural insights into the function of type IB topoisomerases. Curr Opin Struct Biol 9, 29–36 (1999).

29. Patel, A., Shuman, S. & Mondragon, A. Crystal structure of a bacterial type IB DNA topoisomerase reveals a preassembled active site in the absence of DNA. J Biol Chem 281, 6030–7 (2006).

30. Cheng, C., Kussie, P., Pavletich, N. & Shuman, S. Conservation of structure and mechanism between eukaryotic topoisomerase I and site-specific recombinases. Cell 92, 841–50 (1998).

31. Yang, W. Topoisomerases and site-specific recombinases: similarities in structure and mechanism. Crit Rev Biochem Mol Biol 45, 520–34 (2010).

32. Strumberg, D. et al. Conversion of topoisomerase I cleavage complexes on the leading strand of ribosomal DNA into 5’-phosphorylated DNA double-strand breaks by replication runoff. Mol. Cell. Biol. 20, 3977–87 (2000).

33. Pourquier, P. et al. Trapping of mammalian topoisomerase I and recombinations induced by damaged DNA containing nicks or gaps. Importance of DNA end phosphorylation and camptothecin effects. J Biol Chem 272, 26441–7 (1997).

34. Colley, W.C., van der Merwe, M., Vance, J.R., Burgin, A.B., Jr. & Bjornsti, M.A. Substitution of conserved residues within the active site alters the cleavage religation equilibrium of DNA topoisomerase I. J Biol Chem 279, 54069–78 (2004).

35. Interthal, H., Quigley, P.M., Hol, W.G. & Champoux, J.J. The role of lysine 532 in the catalytic mechanism of human topoisomerase I. J Biol Chem 279, 2984–92 (2004).

36. Jaxel, C., Capranico, G., Kerrigan, D., Kohn, K.W. & Pommier, Y. Effect of local DNA sequence on topoisomerase I cleavage in the presence or absence of camptothecin. J Biol Chem 266, 20418–23 (1991).

37. Chua, E.Y., Vasudevan, D., Davey, G.E., Wu, B. & Davey, C.A. The mechanics behind DNA sequence-dependent properties of the nucleosome. Nucleic Acids Res 40, 6338–52 (2012).

38. Packer, M.J., Dauncey, M.P. & Hunter, C.A. Sequence-dependent DNA structure: dinucleotide conformational maps. J Mol Biol 295, 71–83 (2000).

39. Yang, Z., Carey, J.F. & Champoux, J.J. Mutational analysis of the preferential binding of human topoisomerase I to supercoiled DNA. Febs j 276, 5906–19 (2009).

40. D’Annessa, I. et al. Simulations of DNA topoisomerase 1B bound to supercoiled DNA reveal changes in the flexibility pattern of the enzyme and a secondary protein–DNA binding site. Nucleic Acids Research 42, 9304–9312 (2014).

41. Yang, X., Saha, S., Yang, W., Neuman, K.C. & Pommier, Y. Structural and biochemical basis for DNA and RNA catalysis by human Topoisomerase 3beta. Nat Commun 13, 4656 (2022).

42. Yang, X., Chen, X., Yang, W. & Pommier, Y. Structural insights into human topoisomerase 3beta DNA and RNA catalysis and nucleic acid gate dynamics. Nat Commun 16, 834 (2025).

43. Seol, Y. & Neuman, K.C. Single-Molecule Measurements of Topoisomerase Activity with Magnetic Tweezers. in Single Molecule Enzymology Vol. 778 (eds. Mashanov, G., I. & Batters, C.) 229–241 (Human Press, 2011).

44. Seol, Y. & Neuman, K.C. Magnetic Tweezers for Single-Molecule Manipulation. in Single Molecule Enzymology, Vol. 783 (eds. Peterman E., J. & Wuite, G.) 265–293 (Humana press, 2011).

45. Carter, B.C., Vershinin, M. & Gross, S.P. A Comparison of Step-Detection Methods: How Well Can You Do? Biophysical Journal 94, 306–319 (2008).

